# Unraveling the diversity of N-fixing traits and fixation rates in wild *Zea* taxa

**DOI:** 10.64898/2026.12.17.774771

**Authors:** Keyvan Maleki, Layne Connolly, Nicola Lorenz, Alexander J. Lindsey, Hugo Perales, Vivian Bernau, Richard Dick, Kristin Mercer

## Abstract

Unlike legumes, grasses have traditionally been considered largely dependent on soil-derived nitrogen because they lack specialized nitrogen-fixing symbioses. Recent discoveries of biological nitrogen fixation by diazotrophic microorganisms inhabiting aerial root mucilage in maize have raised fundamental questions about the evolutionary origins of traits facilitating these associations and the extent to which their variation among wild relatives could provide a genetic resource for crop improvement. Here, we investigated phenotypic differentiation in traits associated with biological nitrogen fixation and its correspondence with atmospheric nitrogen acquisition across 28 accessions representing seven wild *Zea* taxa in a common-garden field experiment. Crop progenitor taxa, *Zea mays* ssp. *mexicana* and *Z. mays* ssp. *parviglumis*, generally exhibited greater aerial root development than non-progenitor taxa, whereas mucilage production varied substantially across both groups. Despite pronounced phenotypic differentiation, neither nitrogen stable isotope signatures nor the estimated proportion of nitrogen derived from the atmosphere differed significantly among taxa or accessions. However, progenitor taxa exhibited greater estimated absolute nitrogen fixation per unit area than non-progenitor taxa. Tissue nitrogen concentration also varied significantly, with the non-progenitor *Z. perennis* exhibiting the highest concentration. Variation in biomass and nitrogen concentration likely contributed to differences in absolute nitrogen fixation without corresponding differentiation in proportional atmospheric nitrogen acquisition. These findings suggest that the evolutionary diversification of traits potentially facilitating diazotrophic associations does not necessarily translate into differentiation in realized biological nitrogen fixation under field conditions. Although wild *Zea* taxa represent valuable reservoirs of phenotypic diversity for maize improvement, our results highlight the limitations of selecting for host structural traits alone to enhance biological nitrogen fixation. Integrating host phenotypes with microbial characteristics and environmental responses may therefore provide a more effective strategy for exploiting wild genetic resources to improve nitrogen acquisition in maize.

## Introduction

Nitrogen (N) availability is a primary constraint on plant productivity, and plants have evolved diverse strategies to acquire N, including associations with N-fixing microorganisms (Vitousek et al., 2002; Kiba & Krapp, 2016; Govindasamy et al., 2023; Ali et al., 2025). Although biological N fixation (BNF) is best characterized in legumes, associations between grasses and diazotrophic microorganisms raise important questions about the evolutionary origins and diversification of plant traits that facilitate atmospheric N acquisition (James, 2000; Rosenblueth et al., 2018). Understanding the variation in these traits among crop wild relatives may provide insights into the evolutionary origins of BNF-associated phenotypes in cultivated grasses and identify genetic resources for improving N acquisition in cereal crops (Hufford et al., 2012; Hake & Ross-Ibarra, 2015).

Biological N fixation (BNF), the microbial reduction of atmospheric dinitrogen (N₂) to ammonia, is a promising biological alternative to synthetic N inputs (Saha et al., 2017; Bennett et al., 2020; Soumare et al., 2020). In legumes, this process is supported by specialized nodular symbioses with rhizobia (Schwember et al., 2019). However, cereals such as maize do not form nodules and have therefore traditionally been viewed as largely dependent on soil-derived N (Rosenblueth et al., 2018; Addisu, 2023). Nevertheless, maize can associate with diverse diazotrophic microorganisms inhabiting the rhizosphere, endosphere, and aerial root tissues (Berge et al., 1991; James, 2000; Guo et al., 2023). These associations suggest that *Zea* genotypes may differ in their capacity to support diazotrophic activity through variation in host phenotypes and associated microbial communities.

Recent research has identified certain maize accessions with phenotypic properties that promote diazotrophic BNF activity (Van Deynze et al., 2018; Gao et al., 2023; Martinez-Feria et al., 2024; Connolly et al., 2025). In particular, aerial root mucilage provides a carbohydrate-rich, low-oxygen microenvironment that can support diazotrophic colonization and nitrogenase activity (Van Deynze et al., 2018; Bennett et al., 2020; Pankievicz et al., 2022; Gao et al., 2023; Venado et al., 2025). This indicates that BNF in maize is a plant-mediated and context-dependent process shaped by interactions among host phenotypes, microbial communities, and environmental conditions, particularly moisture availability (Bennett et al., 2020). Phenotypic diversity within wild *Zea* may therefore provide a valuable framework for investigating the evolutionary and functional basis of traits facilitating BNF.

Previous research on N₂ fixation in maize has focused on modern cultivars, specific landraces, or microbial inoculation systems (Van Deynze et al., 2018; Pankievicz et al., 2022; Gao et al., 2023; Connolly et al., 2025). Our recent work has probed how crop evolution, i.e., crop domestication, spread, and improvement, has altered traits related to N fixation in maize (Maleki et al., 2026). Even so, variation within and among wild Zea taxa for N fixation-related traits remains unclear. This represents an important knowledge gap because understanding phenotypic diversity among wild relatives can illuminate the evolutionary sources of variation in cultivated maize and identify potentially valuable traits for crop improvement (Hufford et al., 2012; Hake & Ross-Ibarra, 2015). The genus *Zea* includes crop progenitor, non-progenitor, annual, and perennial taxa that differ markedly in morphology, ecology, and evolutionary history (Hufford et al., 2012; Xu et al., 2022; Chen et al., 2022ab; Rivera-Rodríguez et al., 2023; Li, 2024; Sánchez González et al., 2026). These taxa occupy environments that vary in climate, disturbance regime, and likely nutrient availability, and they express substantial differences in plant architecture, root development, and growth dynamics (Cruz-Cárdenas et al., 2019; Rivera-Rodríguez et al., 2019).

Wild *Zea* taxa may be particularly informative because several persist under nutrient-poor or environmentally heterogeneous conditions, where selection may favor alternative strategies for N acquisition (Gaudin et al., 2011; Salgotra et al., 2022). Such strategies may include enhanced soil N acquisition or greater investment in traits facilitating associations with diazotrophic microorganisms, including carbon allocation to root exudates and aerial root development (Lynch, 2019; Sasse et al., 2018; Adomako et al., 2022; Shen et al., 2026). At the same time, major differences in aerial root production, plant stature, stem architecture, and mucilage exudation capacity among taxa could influence the degree to which plant phenotypes create suitable niches for diazotrophs (Bennett et al., 2020; Connolly et al., 2025; Maleki et al., 2026). However, whether this conspicuous phenotypic diversity in wild Zea corresponds to meaningful divergence in BNF remains unknown. Understanding this relationship is particularly relevant in the context of domestication, as selection for agricultural performance has reshaped plant architecture, resource allocation, and plant–microbial interactions, potentially altering the expression of ancestral traits associated with N₂ fixation (Duvick & Cassman, 1999; Duvick, 2005; Hake & Ross-Ibarra, 2015; Soldan et al., 2021; Zhang et al., 2023; Alavez et al., 2026; Favela et al., 2026; Maleki et al., 2026).

Therefore, our objective was to characterize phenotypic differentiation in BNF-associated traits across wild *Zea* and determine whether this differentiation corresponds to variation in atmospheric N acquisition under field conditions. We quantified aerial root and mucilage traits, as well as plant growth metrics, at both taxon and accession levels. Using the ¹⁵N natural abundance approach, we evaluated tissue N concentration, δ¹⁵N, the estimated proportion of N derived from the atmosphere (%Ndfa), and estimated absolute N fixation (kg ha⁻¹) across a diverse set of wild *Zea* accessions in a common-garden field experiment. By comparing crop progenitor and non-progenitor taxa, we sought to better understand the evolutionary sources of BNF-associated phenotypic variation and its potential relevance to maize improvement.

## Materials and Methods

### *Experimental Design and Wild* Zea *Accessions*

The field trial was conducted during the 2024 growing season at the Waterman Agricultural and Natural Resources Laboratory (40°00′32.4″N, 83°02′14.5″W; 226 masl) in Columbus, OH, where the soil is a Crosby silt loam (fine, mixed, active, mesic Aeric Epiaqualf). The experiment had a randomized complete block design with four replications of each 32 accessions, 28 of which were wild *Zea* and four were reference species. Each accession was randomly assigned to plots within each block. Each plot included one row of five plants. Rows were spaced 0.75 m apart with plants spaced 0.33 m apart within each row. In total, the design had 128 plots or experimental units.

The 28 wild *Zea* accessions used included 18 maize progenitors (9 each from *Z. mays* ssp*. parviglumis* and *Z. mays* ssp. *mexicana*) and 10 non-progenitors (three from *Z. diploperennis,* one from *Z. mays ssp. huehuetenangensis,* two from *Z. luxurians*, one from *Z. nicaraguensis*, and two *Z. perennis*; taxanomic nomenclature is as recommended by Sánchez González et al., 2026; Table S1). We included two other species, sunflower (*Helianthus annuus*) and sorghum Sudangrass (*Sorghum* × *drummondii*), as putative non-N₂-fixing references as recommended in the literature (Schittenhelm, & Schroetter, 2014; Venado et al., 2025). We also included two improved varieties (Painted Mountain and FOS 8500), which have consistently exhibited very low BNF (Goldstein and White 2022; Connolly et al., 2025; Maleki et al., 2026).

The selection of accessions of these *Zea* taxa from the USDA collection was based on the following rationale. To access a comprehensive list of available wild *Zea* accessions, along with associated location information, we used the USDA-ARS Germplasm Resources Information Network (GRIN; https://npgsweb.ars-grin.gov/gringlobal/accessiondetail?id=1373914). The GRIN database provided details on the accession name, date, elevation, and geographic coordinates of the collection location (National Plant Germplasm System, United States Department of Agriculture-Agricultural Research Service. 2025. GRIN-Global. https://npgsweb.ars-grin.gov/gringlobal/search). The final selection of accessions was based on availability of seeds, diversity of geographic collection location, and known phenotypic diversity. We deliberately included a greater number of accessions from the crop progenitor taxa (*Zea mays* ssp. *parviglumis* and *Z. mays* ssp. *mexicana*) because of their close evolutionary relationship to cultivated maize and their relevance for understanding variation in traits potentially associated with biological N₂ fixation. Greater representation of these taxa also allowed us to capture within-taxon phenotypic diversity across geographically and environmentally distinct populations, while including non-progenitor taxa provided a broader evolutionary context for evaluating variation in BNF-related traits across the genus *Zea*.

### Field Management

For the field experiment, we chose a field with low soil N. Additional N inputs to the soil were minimized to facilitate assessment of biological N_2_ fixation, with a total of 10 kg N ha⁻¹ applied as ammonium sulfate in two split applications (two weeks apart) at the V4–V6 developmental stages (Iowa State University method; Abendroth & Klein, 2011).

Irrigation risers fitted with misting heads were used to increase local humidity within the plant canopy and promote mucilage production on aerial roots developing at nodes along the stem. Irrigation was applied five times per day during the morning period (07:00–11:00 h, Monday–Friday), with each event initially lasting approximately 7 minutes. During later stages of the season, particularly under hot and dry conditions, the duration was increased to 10 minutes per application in an effort to enhance canopy moisture. Despite this high-frequency misting regime, field observations indicated that humidity levels were sometimes insufficient to uniformly induce mucilage production, likely due to rapid evaporation and uneven water distribution across plots. Although the irrigation system generally maintained high relative humidity levels (approximately 90% in the morning), its effectiveness was often reduced by prevailing environmental conditions, particularly higher temperatures, persistent wind, and evaporative demand. The system was therefore primarily aimed at providing transient humidity pulses rather than sustained soil moisture or constant vapor pressure values within the canopy.

### Plant phenotyping

Multiple phenotypic traits linked to biological N_2_ fixation were measured. Mucilage production was assessed qualitatively using an ordinal scoring system developed to capture both the quantity and physical characteristics of exudates (Maleki et al., 2026). Scores ranged from 0 (no visible mucilage) to 3 (copious exudation with visible droplets dripping from aerial roots). Evaluations were conducted weekly throughout the growing season with additional observations following rainfall events, when elevated humidity conditions can stimulate mucilage release. Measurements were restricted to younger aerial roots, which exhibit higher exudation activity compared with older nodes (Pankievicz et al., 2022). For statistical analyses, mucilage expression was simplified to an observational scale variable (0 = no visible mucilage to 3 = copious exudation with visible droplets dripping from aerial roots; Maleki et al., 2026). In addition to mucilage, a suite of phenotypic traits were measured, including aerial root related traits [the number of node layers bearing aerial roots (ARLN), aerial root biomass, and aerial root diameter (mm)] and growth and performance traits [lengths of the first and second internodes (cm), stem diameter (mm), plant height (cm), and plant biomass (kg ha^-1^) at harvest]. Plants were sampled at the VT–R2 developmental stages, and three plants per subplot were destructively harvested for trait measurements. A more detailed account of data collection procedures is provided in the Supporting Information.

### N isotopic measurements

The ¹⁵N natural abundance technique (Van Deynze et al., 2018; Högberg, 1997; Unkovich et al., 2008; Pang et al., 2023) was used to measure N_2_ fixation (BNF). This method is based on differences in the ^15^N isotopic concentration between atmospheric N₂ and soil-derived N. Atmospheric N_2_ has low ^15^N enrichment (signature near 0‰ ^15^N, meaning the air is dominated by ¹⁴N) while soil-derived N pools are enriched in ¹⁵N as a result of fractionation during microbial transformations, such as mineralization, nitrification, denitrification, and volatilization (Shearer & Kohl, 1986; Boddey et al., 2000; Amundson et al., 2003; Cox et al., 2022). Consequently, plants that acquire a portion of their N through biological fixation tend to have higher concentrations of ^14^N (i.e., lower δ¹⁵N values) compared with non-fixing reference species that rely predominantly on soil N (Högberg, 1997; Unkovich et al., 2008; Pang et al., 2023). The four reference plants were used as a standard to account for background ^15^N derived from the soil and used in the Ndfa (%) calculation shown below.

Aboveground biomass, including shoot tissue and aerial roots, was sampled from up to three plants per subplot at the VT–R2 developmental stages. Harvested material was mechanically processed using a woodchipper, after which subsamples were oven-dried at 55°C to a constant weight and ground to a fine powder (100 mesh) using a Udy cyclone mill (UDY Corporation, CO, USA). To minimize cross-sample contamination, both the mill and woodchipper were thoroughly cleaned between samples using vacuuming, compressed air, and, for the mill, disassembly and cleaning with 80% ethanol. For isotopic analysis, approximately 5 mg of dried material was weighed and sealed in tin capsules and then analyzed using an elemental analyzer (CHN EA 1108, Carlo Erba Instruments, Italy) interfaced with a Delta V Advantage isotope ratio mass spectrometer.

Isotopic composition was expressed as δ¹⁵N (‰) relative to atmospheric N₂ following standard conventions (Coplen, 2011):

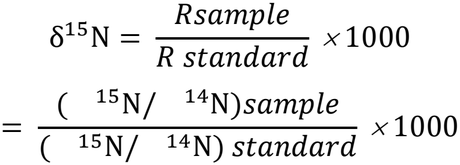

where R represents the ratio of ¹⁵N over ¹⁴N. Atmospheric N₂ (δ¹⁵N (R standard) = 0.00366295) served as the standard, and acetanilide was used for calibration. The proportion of N derived from atmospheric fixation (%Ndfa) was calculated as follows (Boddey et al., 2000; Sarr et al., 2016):

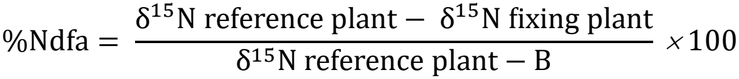

where B represents the δ¹⁵N abundance in atmospheric N (assumed to be zero) (Unkovich et al., 2008; Boddey et al., 2000; Sarr et al., 2016). The amount of fixed N_2_ (kg ha^-1^) was calculate by multiplying %Ndfa by the N concentration and total aboveground biomass as suggested by Barros *et al*. (2020). Total aboveground N accumulation was calculated as the product of aboveground dry biomass and plant N concentration. The estimated amount of biologically fixed N was then calculated by multiplying total aboveground N accumulation by the proportion of N derived from atmospheric fixation (%Ndfa):

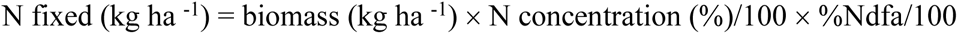

Where Biomass is total aboveground dry biomass per hectare. N concentration is the percentage of nitrogen in the sampled aboveground plant tissue. %Ndfa is the estimated percentage of plant nitrogen derived from atmospheric N₂ fixation.

### Statistical Analyses

All aerial root, growth and performance and N isotopic phenotypic traits were analyzed using generalized linear mixed models (GLMM) implemented in R (v4.4.1; R Core Team, 2024) with the packages *lme4*, *lmerTest*, and *emmeans*. To ensure consistency and reproducibility of results, parallel analyses were conducted in SAS (v9.4), yielding equivalent outcomes. Competing model structures and error distributions were compared using Akaike’s Information Criterion (AIC). As a count variable, aerial root layer number (ARLN) was analyzed using a negative binomial distribution with a log link to account for overdispersion, whereas continuous traits were analyzed using Gaussian distributions with identity links when model assumptions were satisfied.

To capture variation at different levels, we implemented two complementary modeling approaches. First, to evaluate differences among taxonomic categories (hereafter “type or taxa”; e.g., *Z. mays* ssp. *parviglumis*, *Z. mays* ssp. *mexicana*, *Z. diploperennis, Z mays* ssp*. huehuetenangensis, Z. luxurians, Z. luxurians subsp. Nicaraguensis and Z. perennis* following Sánchez González et al., 2026), taxa was included as a fixed effect. In this model, block, accession nested within taxa, and their interaction were specified as random effects. Second, to assess variation among individual accessions irrespective of type, accession was treated as the fixed effect. In this case, block and the block-by-accession interaction were included as random effects. Denominator degrees of freedom were estimated using the Kenward–Roger approximation. Mean separations were evaluated using estimated marginal means (least-squares means), with pairwise comparisons with the Tukey Kramer adjustment method to control for multiple comparisons. The contribution of random effects was assessed through Wald χ² statistics and likelihood-based tests parameters. Differences between crop progenitor and non-progenitor taxa were estimated using contrasts (H_0_: progenitor − non-progenitor = 0) through the *ESTIMATE* statement (SAS v9.4; SAS Institute, Cary, NC, USA).

## Results

### Plant traits related to biological nitrogen fixation

#### Aerial root traits

Aerial root layer number (ARLN), aerial root diameter, and aerial root biomass varied substantially among accessions (Table 1; Figs. 1 and 3). Accessions had from approximately 4 to 13 nodes bearing aerial roots, illustrating substantial variation both among and within taxa. Several *Zea mays* ssp. *mexicana* accessions, including PI 701856 and PI 791854, had the greatest numbers of nodes with roots, while another Mexicana accession (Ames 21857) had very few. Some *Z. luxurians* (Ames 21879 and PI 441933), a *Z. mays* ssp. *parviglumis* (PI 701870) and *Z. perennis* (Ames 21875) also had few layers of roots. Aerial root diameter ranged from approximately 1.5 to 5.0 mm among accessions, with two Z. *luxurians* accessions (PI 441933 and PI 441934) and a Z. *mays* ssp. *mexicana* (PI 701854) having the thickest roots. In contrast, Z. *diploperennis* accessions (Ames 21890 and PI 462368) exhibited the thinnest aerial roots. Thus, although progenitor accessions frequently occupied the upper portion of the distributions for ARLN and aerial root diameter, substantial variation occurred within both progenitor and non-progenitor groups.

**Figure 1.**
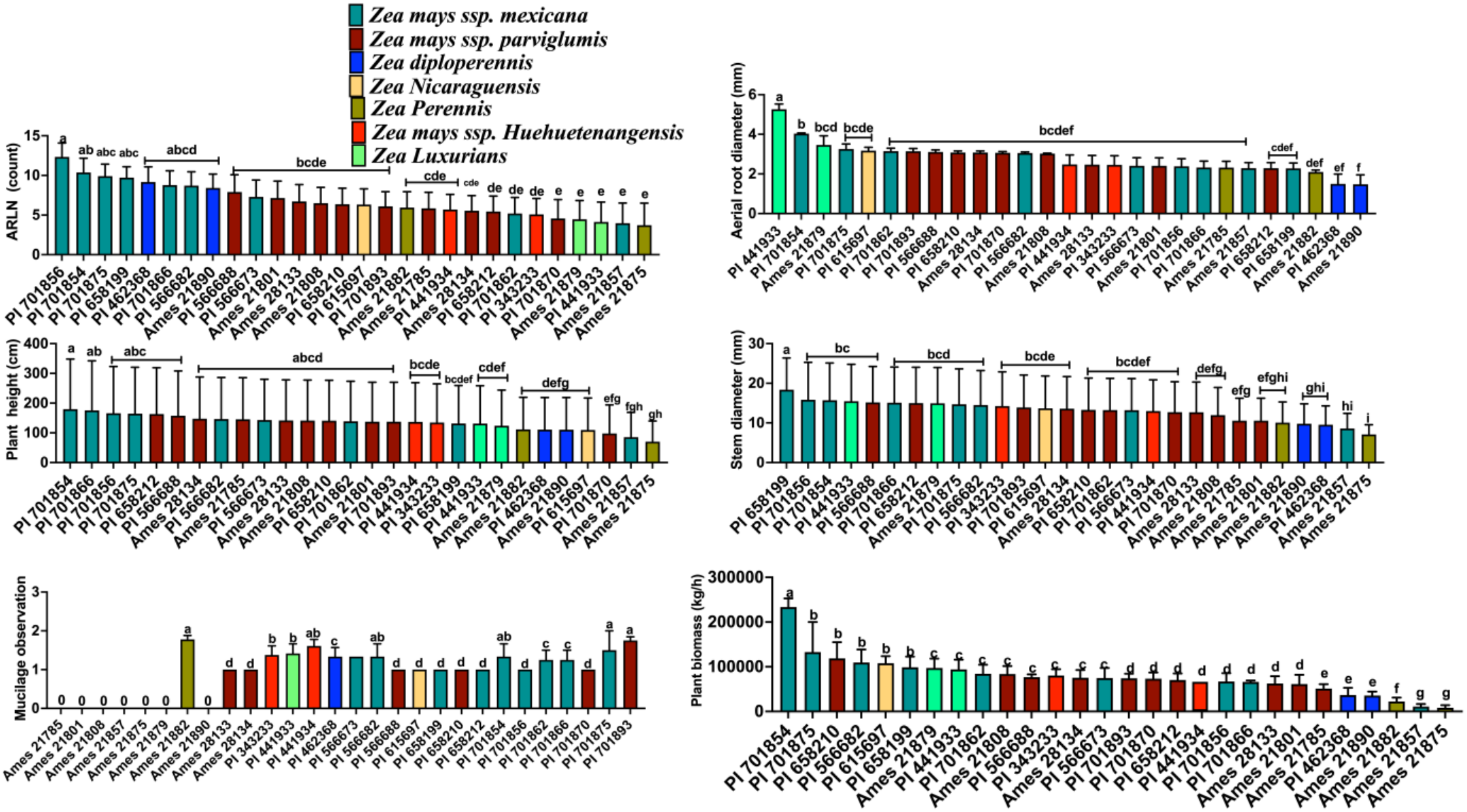
Least squares means (± SE) of phenotypic traits, mucilage observation and plant biomass across *Zea* taxa, estimated from generalized linear mixed models. Panels show (top left) aerial root layer number (ARLN), (top right) aerial root diameter, (middle left) plant height, (middle right) stem diameter, (bottom left) mucilage observation, and (bottom right) plant biomass. Means were adjusted for block effects and, where appropriate, modeled using a negative binomial distribution with a log link function (ARLN). Different lowercase letters indicate significant differences among taxa based on Tukey–Kramer multiple comparisons (α = 0.05). Taxa sharing a letter within a panel do not differ from one another.

**Table 1.**
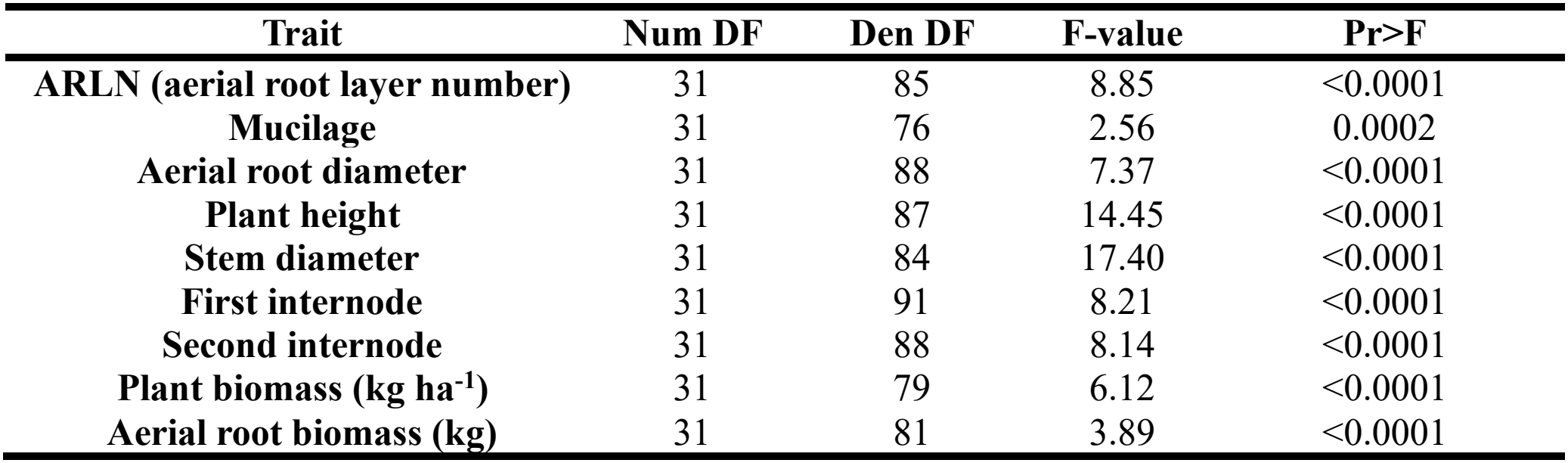
The effect of accession on phenotypic traits of *Zea* taxa from a generalized linear mixed model. Num DF and Den DF refer to numerator degrees of freedom and denominator degrees of freedom, respectively.

Aerial root biomass also differed markedly among taxa and accessions (Fig. 3). Values ranged from nearly 0 to approximately 0.32 kg plant⁻¹, representing more than an order of magnitude of variation across the sampled accessions. The greatest aerial root biomass was observed for PI 701854 (*Z. mays* ssp. *mexicana*), at approximately 0.32 kg, an accession that also exhibited relatively high ARLN and aerial root diameter (Fig. 1), followed by PI 701866 (*Z. mays* ssp. *mexicana*), at approximately 0.18 kg, and PI 701875 (*Z. mays* ssp. *mexicana*), at approximately 0.13 kg. Several additional accessions had intermediate values of approximately 0.06–0.10 kg, whereas many accessions produced <0.05 kg of aerial root biomass. At the lower extreme, several accessions, including *Z. luxurians* (Ames 21879) and one *Z. mays* ssp. *mexicana* (Ames 21857), produced little aerial root biomass. The accession-level distribution therefore showed that *Z. mays* ssp. *mexicana* was particularly well represented among accessions with high aerial root biomass, although substantial within-taxon variation was evident and some non-progenitor accessions also exhibited relatively intermediate to high values.

These accession-level patterns resulted in significant differentiation among taxa (Table 2; Figs. 2, 3). For ARLN, *Z. mays* ssp. *mexicana* and *Z. diploperennis* exhibited the greatest values, reaching approximately seven layers of nodes bearing aerial roots at the taxon level, whereas *Z. mays* ssp. *parviglumis* and several non-progenitor taxa exhibited fewer aerial root bearing nodes. Aerial root diameter showed a somewhat different taxonomic pattern. In particular, *Z. luxurians* exhibited relatively thick aerial roots despite comparatively low ARLN, whereas *Z. perennis, Z. diploperennis,* and *Z. mays* ssp. *parviglumis* were among the taxa with thinner aerial roots. Taxonomic differentiation was especially pronounced for aerial root biomass (Fig. 3). *Z. mays* ssp. *mexicana*, one of the crop progenitors, had the greatest aerial root biomass along with the non-progenitor taxa, *Z. nicaraguensis* (Fig 3), demonstrating that high biomass was not restricted to progenitor taxa. *Z. mays* ssp. *parviglumis* and *Z. mays* ssp. *huehuetenangensis* had intermediate values of approximately 0.05 and 0.04 kg, respectively, whereas *Z. diploperennis*, *Z. perennis*, and *Z. luxurians* had lower mean values of approximately 0.03–0.04 kg (Fig 3). Thus, the taxon-level means reflected the broad accession-level distributions; the high mean of *Z. mays* ssp. *mexicana* was associated with several high biomass accessions, whereas other taxa were concentrated predominantly toward the lower end of the accession distribution (Fig 3).

**Figure 2.**
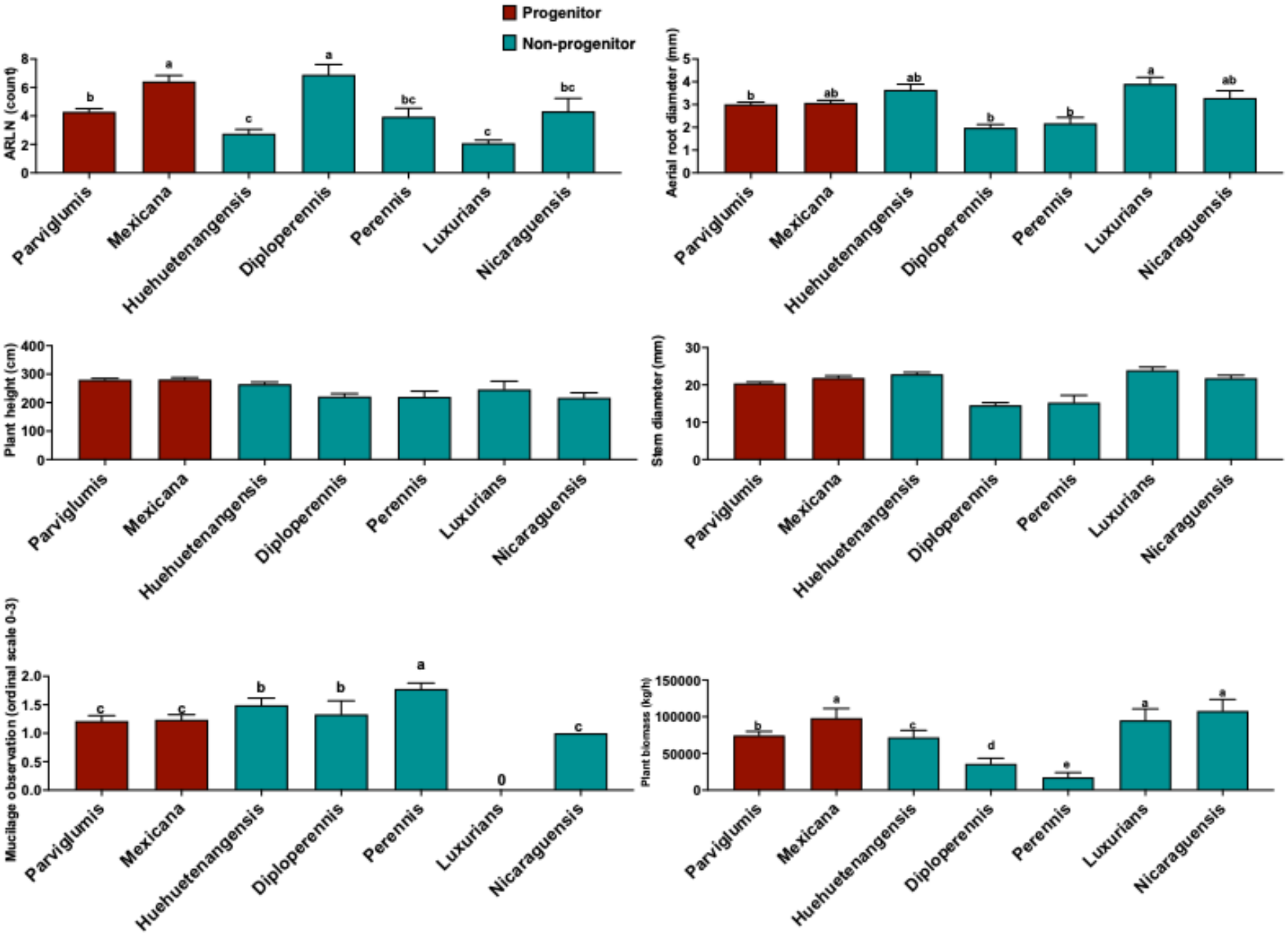
Least squares means (± SE) of six phenotypic traits across *Zea* taxa, estimated from generalized linear mixed models. Panels show (top left) aerial root layer number (ARLN), (top right) aerial root diameter, (middle left) plant height, (middle right) stem diameter, (bottom left) mucilage observation, and (bottom right) plant biomass. Means were adjusted for block effects and, where appropriate, modeled using a negative binomial distribution with a log link function (ARLN). Different lowercase letters indicate significant differences among taxa based on Tukey–Kramer multiple comparisons (α = 0.05). Taxa sharing a letter within a panel do not differ from one another. Bar colors distinguish progenitor taxa (red) from non-progenitor taxa (teal). Despite the use of a link function, the values shown in the figure are presented on the response (data) scale rather than the link scale.

**Figure 3.**
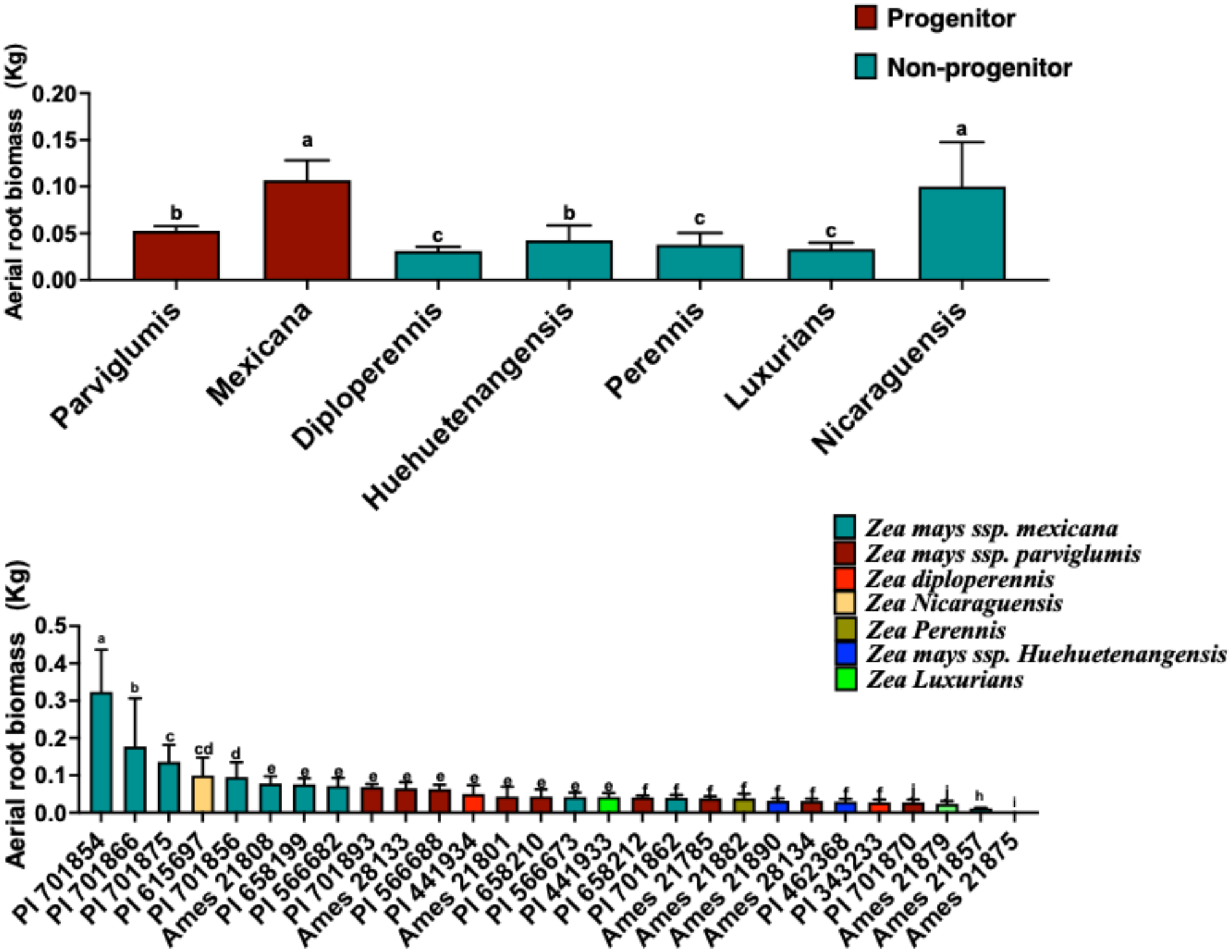
Least squares means (± SE) of aerial root biomass across different types and accessions of *Zea* taxa, estimated from generalized linear mixed models. Different lowercase letters indicate significant differences among taxa based on Tukey–Kramer multiple comparisons (α = 0.05).

**Table 2.** The effect of wild *Zea* taxa (*Z. mays* ssp. *parviglumis*, *Z. mays* ssp. *mexicana*, *Z. diploperennis, Z. mays* ssp. *huehuetenangensis*, *Z. luxurians*, *Zea nicaraguensis* and *Z. perennis*) on phenotypic traits of *Zea* taxa. A generalized linear mixed model with accession as a fixed effect and block as a random effect was used to estimate the effect of accession on phenotypic traits. Num DF and Den DF refer to numerator degrees of freedom and denominator degrees of freedom, respectively.

| **Trait** | **Num DF** | **Den DF** | **F-value** | **Pr>F** |
|---|---|---|---|---|
| **ARLN (aerial root layer number)** | 6 | 94 | 2.90 | 0.0057 |
| **Mucilage** | 6 | 67 | 4.23 | 0.0002 |
| **Aerial root diameter** | 6 | 78 | 4.01 | 0.0003 |
| **Plant height** | 6 | 88 | 1.71 | 0.1057 |
| **Stem diameter** | 6 | 86 | 1.40 | 0.2047 |
| **First internode** | 6 | 85 | 1.22 | 0.2885 |
| **Second internode** | 6 | 90 | 2.38 | 0.2017 |
| **Plant biomass (kg/ha<sup>-1</sup>)** | 6 | 76 | 4.21 | <0.0001 |
| **Aerial root biomass (kg)** | 6 | 64 | 367 | <0.0001 |

Finally, contrasts between crop progenitor and non-progenitor taxa showed an overall tendency toward greater aerial root development in crop progenitors (Table 3). Crop progenitors had significantly greater ARLN and aerial root biomass than non-progenitors, consistent with the frequent occurrence of *Z. mays* ssp. *mexicana* accessions toward the upper ends of these trait distributions. However, the accession- and taxon-level results also demonstrate substantial heterogeneity within these broader evolutionary groups. In particular, the relatively high aerial root biomass of the non-progenitor *Z. nicaraguensis* illustrates that the progenitor–non-progenitor contrast does not fully capture the diversity of aerial root phenotypes across *Zea*.

**Table 3.**
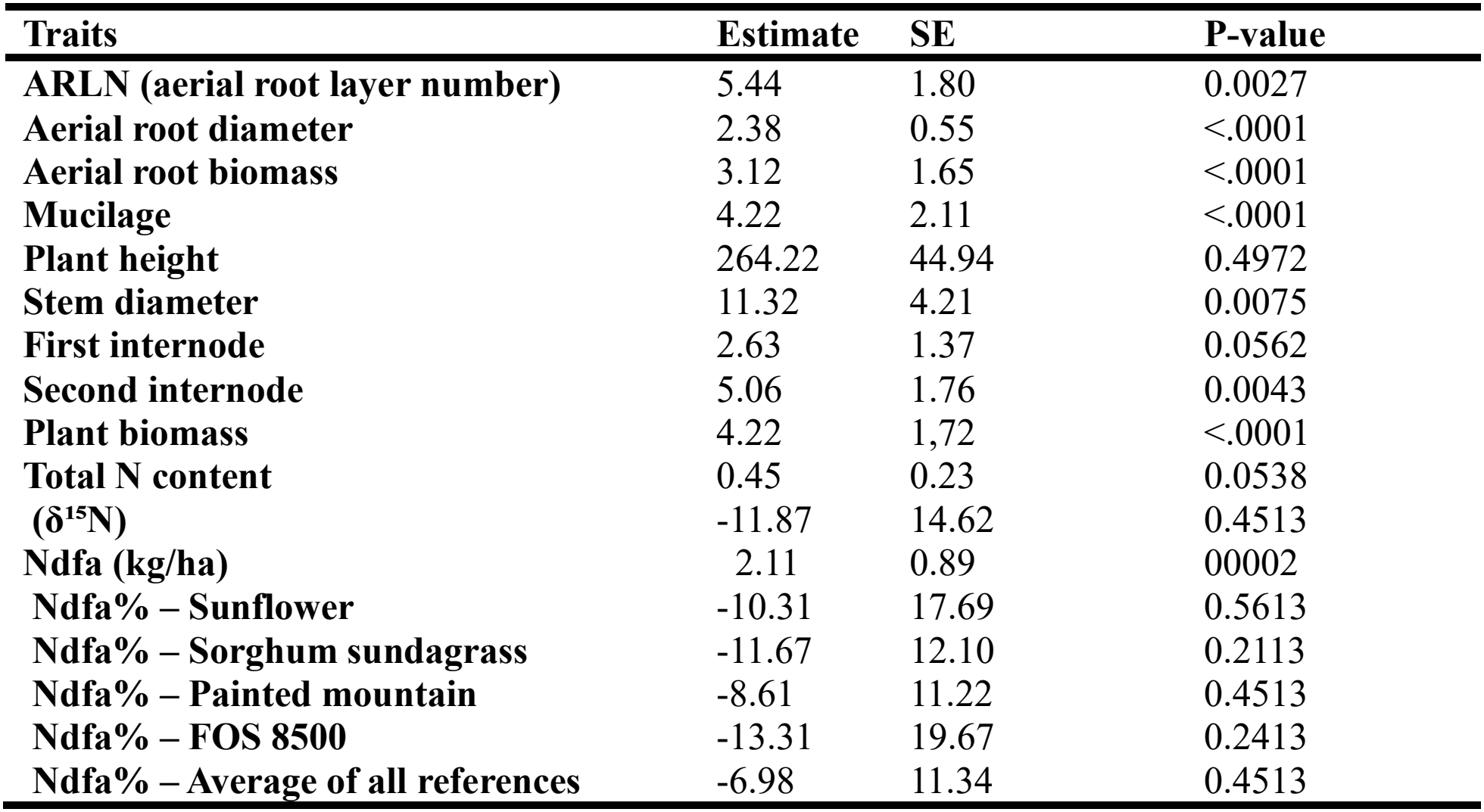
Contrast between non-progenitor and progenitor *Zea* taxa for phenotypic and N-related traits. Estimates represent the difference between groups (progenitor − non-progenitor), such that positive values indicate higher trait values in progenitor taxa.

#### Mucilage production

Mucilage production varied substantially among accessions, ranging from no visible mucilage (score = 0) to approximately 1.8 on the 0–3 observational scale (Table 1; Fig 1; 2). Among progenitors, *Zea mays* ssp. *parviglumis* exhibited relatively high mucilage production in PI 701893, and *Z. mays* ssp. *mexicana* accessions (PI 701975, PI 701854, and PI 566673) generally showed elevated mucilage levels. Among non-progenitors, *Z. perennis* (Ames 21882) produced relatively high amounts of mucilage, whereas *Z. luxurians* accessions, including Ames 21879, showed little or no detectable mucilage. The distribution of accessions further indicated considerable variation within taxa. Accessions of *Z. mays* ssp. *mexicana* and *Z. mays* ssp. *parviglumis* were distributed across the observed range rather than forming a single high-mucilage group (Fig 1). Accessions belonging to *Z. diploperennis*, *Z mays* ssp*. huehuetenangensis*, and *Z. nicaraguensis* generally occupied intermediate portions of the distribution (Fig 1).

Mucilage production also varied significantly among *Zea* taxa (Table 2; Fig. 2), with *Z. perennis* exhibiting the highest taxon-level mean (∼1.8; Fig 2). *Z. diploperennis* and *Z mays* ssp*. huehuetenangensis* showed intermediate mucilage production (∼1.3–1.5; Fig 2), whereas *Z. mays* ssp. *parviglumis*, *Z. mays* ssp. *mexicana*, and *Z. nicaraguensis* had comparatively lower means (∼1.0–1.2; Fig 2). *Z. luxurians* showed no detectable mucilage at the taxon level. Overall, mucilage production did not show a consistent separation between crop progenitor and non-progenitor taxa. Notably, all non-progenitor taxa except Z. *luxurians* exhibited mucilage production comparable to or greater than that of the progenitor taxa, with *Z. perennis* showing the highest mean mucilage score (∼1.8). In contrast, Z. *luxurians* exhibited little or no detectable mucilage despite producing relatively thick aerial roots, further suggesting that aerial root morphology and mucilage production do not necessarily vary together across wild *Zea* taxa.

#### Vegetative and growth traits

Similar to aerial root traits, vegetative traits exhibited broad variation among accessions, including substantial variation in plant height, stem diameter, and internode length (Table 1; Fig. 1; Fig. S2). Plant height ranged from approximately 70 to 170 cm across accessions. The tallest accessions predominantly belonged to Z. *mays* ssp. *mexicana*, including PI 701856, PI 701866, PI 701854, and PI 701875, whereas an accession of Z. *perennis* was among the shortest. However, accessions from both progenitor and non-progenitor taxa were distributed across intermediate plant heights, indicating substantial within-group variation. Stem diameter likewise varied broadly among accessions, ranging from approximately 7 to 18 mm (Fig. 1). Several *Z. mays* ssp. *mexicana* accessions had the thickest stems, whereas *Z. perennis* accessions were generally among those with the thinnest stems. Nevertheless, non-progenitor taxa were distributed across much of the observed range, with accessions of *Z. luxurians*, *Z mays* ssp*. huehuetenangensis*, and *Z. nicaraguensis* exhibiting intermediate-to-high stem diameters. Internode lengths also varied substantially among accessions (Fig. S2), demonstrating that variation in vegetative architecture was present both within and among taxa rather than being restricted to the progenitor–non-progenitor division.

Despite this substantial accession-level variation, plant height, stem diameter, and internode lengths did not differ significantly among the seven *Zea* taxa (Table 2; Fig. 2; Fig. S2). However, planned contrasts between progenitor and non-progenitor groups revealed significant differences in stem diameter and second internode length (Table 3). Progenitors exhibited wider stems (mean contrast = 11.32 mm, P = 0.0075) and longer second internodes (mean contrast = 5.06 mm, P = 0.0043) than non-progenitors. Thus, although vegetative traits showed substantial variation among accessions, we only saw differences between progenitor and non-progenitor taxa in stem diameter and second internode length.

#### Plant biomass

Plant biomass also varied significantly among accessions (Table 1), ranging over more than an order of magnitude from approximately 10,000 to 230,000 kg ha⁻¹. PI 701854 (*Z. mays* ssp. *mexicana*) exhibited the greatest biomass (∼230,000 kg ha⁻¹), followed by PI 701875 (*Z. mays* ssp. *mexicana*; ∼150,000 kg ha⁻¹) and PI 658210 (*Z. mays* ssp. *parviglumis*; ∼120,000 kg ha⁻¹). Many other accessions clustered at intermediate values of approximately 50,000–110,000 kg ha⁻¹, whereas Ames 21857 (*Z. mays* ssp. *mexicana*) was among the lowest-biomass accessions (∼10,000 kg ha⁻¹). Substantial within-taxon variation was particularly evident among the more extensively sampled progenitor taxa. For example, biomass ranged from approximately 10,000 to 230,000 kg ha⁻¹ among *Z. mays* ssp. *mexicana* accessions and from approximately 60,000 kg ha⁻¹ (PI 658212) to 120,000 kg ha⁻¹ (PI 658210) among *Z. mays* ssp. *parviglumis* accessions. However, the greater number of accessions sampled from these progenitor taxa should be considered when interpreting the extent of within-taxon variation relative to non-progenitor taxa.

Plant biomass also differed significantly among taxa (Table 2; Fig. 2). At the taxon level, *Z. nicaraguensis* (∼105,000 kg ha⁻¹), *Z. mays* ssp. *mexicana* (∼95,000 kg ha⁻¹), and *Z. luxurians* (∼90,000 kg ha⁻¹) exhibited the greatest biomass. *Z. mays* ssp. *parviglumis* and *Z mays* ssp*. huehuetenangensis* had intermediate means while and *Z. diploperennis* and *Z. perennis* exhibited the lowest biomass. Consequently, the taxon-level pattern was not characterized by a simple separation between progenitors and non-progenitors. Despite the fact that non-progenitors *Z. nicaraguensis* and *Z. luxurians* exhibited high biomass, the progenitor–non-progenitor contrast indicated significantly greater biomass overall in progenitor taxa (Table 3).

### Biological N fixation-related traits

#### Total N content

Total N content differed significantly among accessions (F = 5.30, P < 0.0001; Table 4; Fig. 4), ranging from approximately 0.45% to 1.05% N. A *Z. perennis* accession (Ames 21882, 1.05%) and two *Z. mays* ssp. *mexicana* accessions (PI 701854, 0.90% and PI 701866, 0.85%) exhibited the highest total N content (Fig. 4). Most accessions clustered between approximately 0.55% and 0.80% N. At the lower end of the distribution, total N content ranged from approximately 0.45% to 0.55% among accessions. Accessions of both Z. *mays* ssp. *mexicana* and Z. *mays* ssp. *parviglumis* were distributed across a broad range of total N concentrations, indicating appreciable variation within these progenitor taxa. Although the accession with the highest total N content belonged to the non-progenitor Z. *perennis*, the broad distribution of values among progenitor accessions suggests that variation in total N content was not confined to a particular evolutionary group.

**Figure 4.**
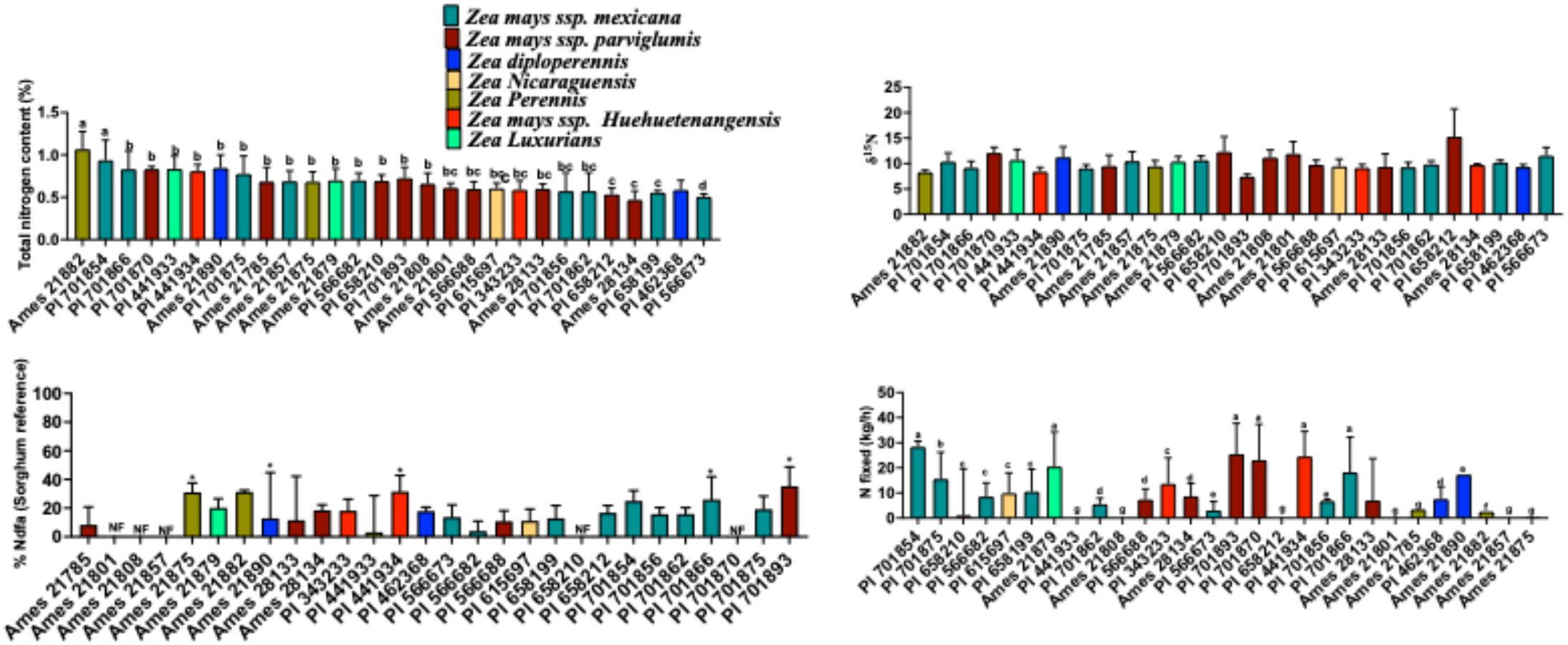
Least squares means (± SE) of nitrogen fixation related traits across accessions of *Zea* taxa estimated from generalized linear mixed models. Panels show (top left) total nitrogen content, (top right) δ^15^N, (bottom left) percent N derived from the atmosphere (%Ndfa with sorghum Sudangrass used as a reference for calculations), and (bottom right) N fixed kg/ha^-1^. Within a panel, means sharing lowercase letters are not significantly different based on Tukey–Kramer multiple comparisons (α = 0.05). “NF” on %Ndfa panel means “non-fixing” since estimates were below zero.

**Table 4.** The effect of accession on N traits of *Zea* taxa from a generalized linear mixed model. Num DF and Den DF refer to numerator degrees of freedom and denominator degrees of freedom, respectively.

| **Reference** | **Num DF** | **Den DF** | **F-value** | **Pr>F** |
|---|---|---|---|---|
| **Total N content** | 31 | 90 | 5.30 | <0.0001 |
| **δ<sup>15</sup>N** | 31 | 79 | 4.65 | 0.2255 |
| **Ndfa (kg/ha) (Sorghum Sudangrass)** | 31 | 79 | 2.04 | 0.0001 |
| **%Ndfa (Sunflower)** | 31 | 86 | 0.79 | 0.7643 |
| **%Ndfa (Sorghum Sudangrass)** | 31 | 56 | 1.17 | 0.2953 |
| **%Ndfa (Painted mountain, improved variety)** | 31 | 86 | 0.78 | 0.7760 |
| **%Ndfa (FOS 8500, improved variety)** | 31 | 85 | 0.77 | 0.7762 |
| **%Ndfa (Average of all references)** | 31 | 86 | 0.79 | 0.7767 |

Taxa significantly influenced total N content (Table 5; Fig. 5). *Z. perennis* exhibited the highest mean total N content (∼0.90%), whereas the other six taxa had means of approximately 0.60–0.80% (Fig 5). Thus, the significant taxon effect was driven primarily by the elevated N content of *Z. perennis* rather than a general separation between progenitor and non-progenitor taxa (Table 3; P = 0.0538).

**Figure 5.**
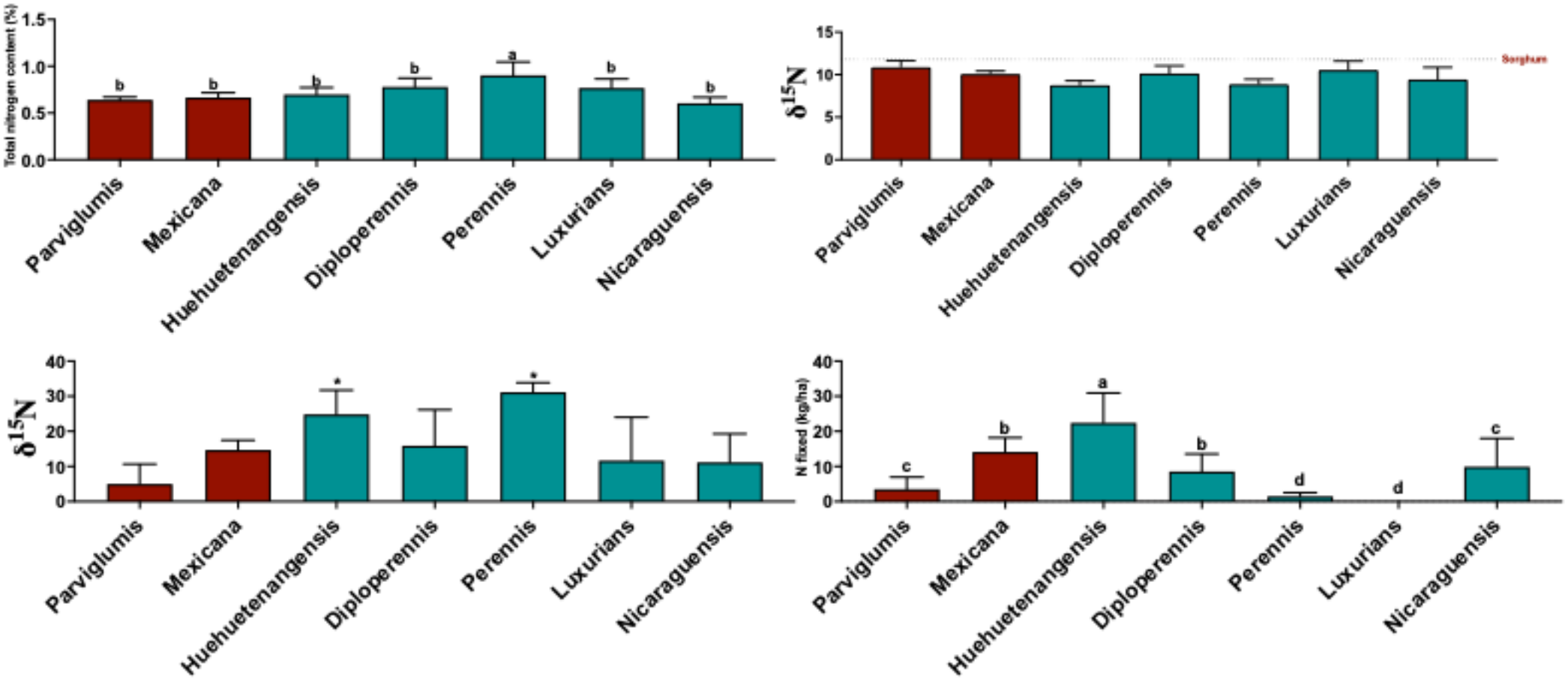
Least squares means (± SE) of (upper left) total N content, (upper right) δ15N, (lower left) percent N derived from the atmosphere (%Ndfa - Sorghum Sudangrass as reference) and (lower right) total N fixed in kg ha^-1^ measured across *Zea* taxa, estimated from generalized linear mixed models. Different lowercase letters indicate significant differences among taxa based on Tukey–Kramer multiple comparisons (α = 0.05). Bar colors distinguish progenitor taxa (red) from non-progenitor taxa (teal).

**Table 5.**
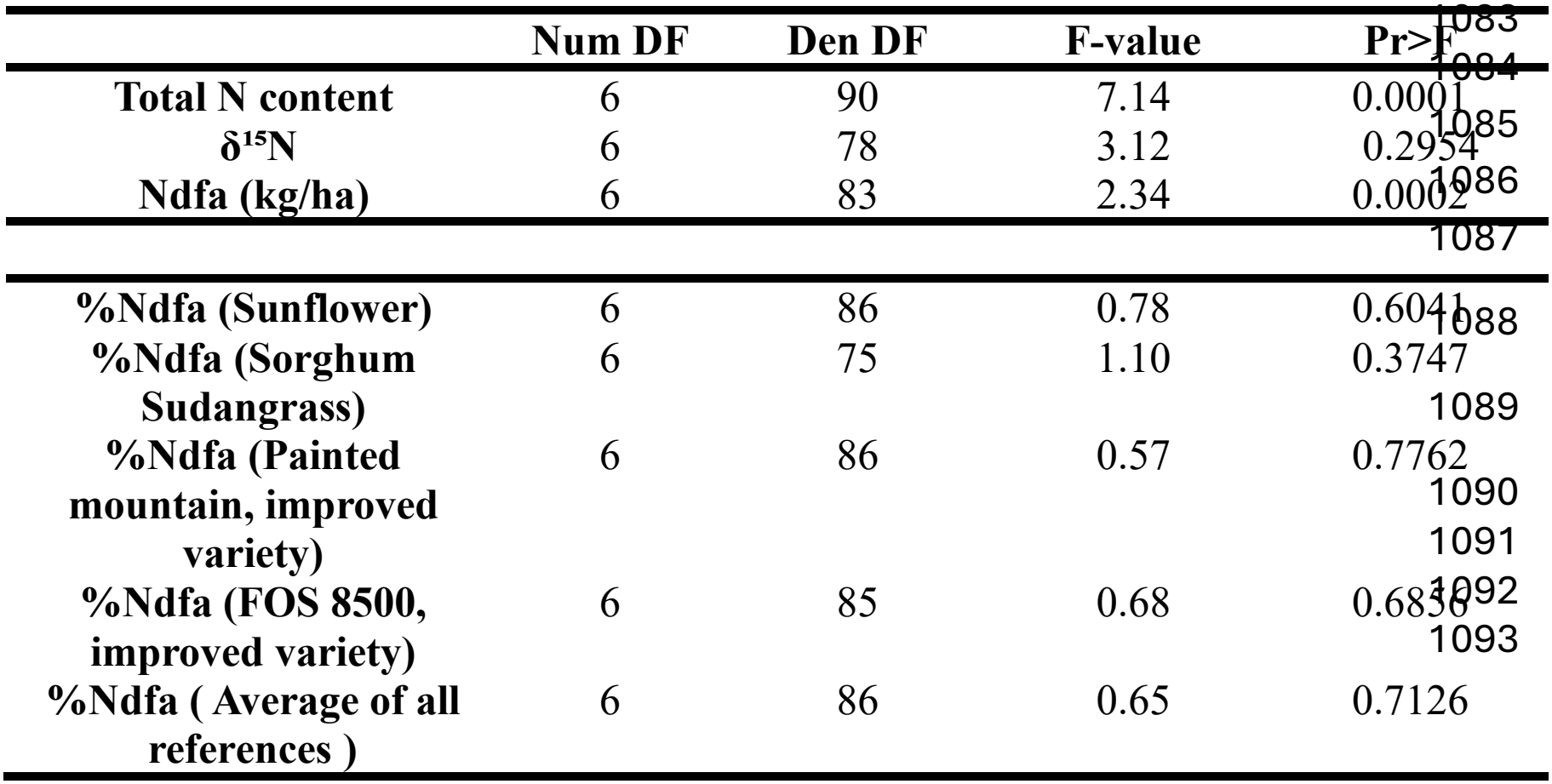
The effect of Zea taxa (Z. mays ssp. parviglumis, Z. mays ssp. mexicana, Z. diploperennis, *Z. mays* ssp. *huehuetenangensis*, *Z. luxurians*, *Zea nicaraguensis* and *Z. perennis* on BNF. A generalized linear mixed model with accession as a fixed effect and block as a random effect were used to estimate the effect of accession on phenotypic traits of *Zea* taxa. Different reference plants used to measure %Ndfa (N derived from atmosphere) are indicated in paretheses. Num DF and Den DF refer to numerator degrees of freedom and denominator degrees of freedom, respectively.

#### δ¹⁵N and %Ndfa

In contrast with total N content, proportional indicators of biological N fixation showed little evidence of differentiation among accessions. Accession did not significantly influence δ¹⁵N (P = 0.2255; Table 4; Fig. 4) or %Ndfa calculated using any of the four reference plants or their average (P = 0.2953 – 0.7767; Table 4; Fig. 4). Across accessions, δ¹⁵N values were generally approximately 7–15‰, while %Ndfa ranged non-significantly from 0-40% when sorghum Sudangrass was used as the non-fixing reference (P = 0.2953; Table 4, Fig. 4; see Table 4 and Fig. S4 for information on analyses from four other references). Interestingly, though they did not differ from each other, five of the wild Zea accessions had %Ndfa values that were significantly larger than 0 (P < 0.05), including accessions from *Z. perennis* (Ames 21875), *Z. diploperennis* (Ames 21890), *Z. mays* ssp. *huehuetenangensis* (PI 441934), *Z. mays* ssp. *mexicana* (PI 701866)and *Z. mays* ssp. *parviglumis* (PI 701893*parviglumis*).

At the taxon level, mean δ¹⁵N values ranged from approximately 8‰ to 10‰ across the seven *Zea* taxa, with no significant differences among taxa (P = 0.2954; Table 5; Fig. 5). The sorghum Sudangrass reference had a higher δ¹⁵N value (∼12‰) than the *Zea* taxa, providing the isotopic contrast used to estimate the proportion of plant N derived from atmospheric fixation. Although %Ndfa did not differ significantly among taxa, *Z. mays* ssp. *huehuetenangensis* and *Z. perennis* exhibited relatively high numerical estimates of approximately 25–30% when sorghum Sudangrass was used as the reference (Fig. 5). However, these estimates should not be interpreted as evidence of greater proportional N₂ fixation in these taxa because differences among taxa were not statistically significant. The lack of significant taxonomic differentiation in %Ndfa was consistent regardless of whether %Ndfa was calculated using sunflower (P = 0.6041), sorghum Sudangrass (P = 0.3747), Painted Mountain (P = 0.7762), FOS 8500 (P = 0.6856), or the average across reference plants (P = 0.7126; Table 5). Thus, neither accession identity nor taxonomic classification significantly explained variation in the estimated proportion of plant N derived from atmospheric fixation.

#### Total N fixed (kg ha⁻¹)

A different pattern emerged when biological nitrogen fixation was expressed as the absolute amount of N fixed per unit area (kg ha⁻¹). Accession identity significantly influenced total N fixed (Table 4; Fig. 4), with estimates ranging from approximately zero to more than 30 kg ha⁻¹. Accessions with relatively high estimates included accessions from Z. *mays* ssp. *parviglumis* (PI 701893), Z. *mays* ssp. *mexicana* (PI 701854), and Z. *luxurians* (Ames 21879), whereas other accessions exhibited substantially lower estimates. These differences revealed considerable accession-level heterogeneity in absolute N fixation, including variation among accessions belonging to the same taxon. Significant differentiation was also observed at the taxon level, with mean N fixed varying by more than an order of magnitude (Table 5; Fig. 5). *Z. mays* ssp. *huehuetenangensis* exhibited the highest reported mean N fixed (approximately 22 kg ha⁻¹), followed by *Z. mays* ssp. *mexicana* (approximately 13 kg ha⁻¹;). Z. *diploperennis* and Z. *nicaraguensis* exhibited intermediate values of approximately 7–9 kg ha⁻¹, whereas Z. *mays* ssp. *parviglumis* had a lower mean of approximately 3 kg ha⁻¹. Z. *perennis* exhibited a mean close to 1 kg ha⁻¹, while Z. *luxurians* had a mean near zero. Thus, absolute N fixation differed among taxa, while accession-level patterns indicated that substantial heterogeneity could also occur within individual taxa.

Importantly, the significant differences in total N fixed (kg ha⁻¹) occurred despite the absence of significant differences in δ¹⁵N or %Ndfa. Because total N fixed was estimated by multiplying the proportion of N derived from atmospheric fixation (%Ndfa) by total aboveground N accumulation (the product of plant N concentration and aboveground biomass), variation in absolute N fixation can arise from differences in biomass production and plant N concentration, even when the proportional contribution of atmospheric N does not differ significantly. Consistent with this distinction, planned progenitor–non-progenitor contrasts showed no significant differences in total N content, δ¹⁵N, or %Ndfa regardless of the reference plant used (Table 3). By contrast, total N fixed was greater for the progenitor than for non-progenitor group (P = 0.0002), further demonstrating that differences in absolute N accumulation can occur independently of detectable differences in proportional BNF.

## Discussion

This study evaluated whether phenotypic diversity in aerial root traits and mucilage production across wild *Zea* taxa translates into functional differences in biological N₂ fixation under field conditions. Aerial root architecture, mucilage production, and plant biomass varied substantially among taxa and accessions, whereas neither δ¹⁵N nor %Ndfa differed significantly. In contrast, tissue N concentration and the estimated total amount of N fixed (kg ha⁻¹) differed significantly among taxa and accessions. Together, these results indicate that phenotypic differentiation in traits putatively associated with BNF is not necessarily accompanied by differentiation in %Ndfa, while variation in the estimated total amount of N fixed reflects the combined contributions of %Ndfa, biomass production, and tissue N concentration.

## Aerial root and growth phenotypes differ among and within wild *Zea* taxa

Aerial root development and mucilage production differed substantially among wild *Zea* taxa and accessions, confirming considerable diversity in traits putatively associated with N₂ fixation. Progenitor taxa generally exhibited greater aerial root development, particularly ARLN and aerial root biomass. In addition to their potential role in BNF, aerial roots contribute to anchorage, water and nutrient acquisition, mechanical stability, and environmental responses, suggesting that their evolution may reflect selection on multiple aspects of plant performance (Sparks, 2023; Reneau et al., 2020; Kamei et al., 2024; Hostetler et al., 2021; Jura-Morawiec et al., 2021; Lopez-Valdivia et al., 2022; Nazari et al., 2026). Similarly, belowground root mucilage serves multiple ecological functions, including microbial recruitment, regulation of rhizosphere hydraulic properties, and maintenance of root–soil contact during soil drying (Sasse et al., 2018; Carminati et al., 2016). Root-associated carbon inputs can also influence microbial activity and carbon utilization in the rhizosphere (Zhang et al., 2020). Variation in aerial root mucilage production may therefore reflect broader differences in root exudation strategies, although whether aboveground and belowground mucilage production covary across wild *Zea* remains unknown.

Variation in aerial root traits may also reflect differences in vegetative architecture and developmental processes (Rasmussen et al., 2018; Betekhtina et al., 2023). We observed substantial variation among accessions in plant height, stem diameter, and internode length, indicating broader differences in vegetative architecture and growth strategies. In grasses, increased stem diameter and plant stature are associated with structural support, hydraulic transport, and competitive ability for light acquisition (Poorter et al., 2012). In contrast, the comparatively reduced stature and biomass of taxa such as *Z. perennis* may reflect allocation strategies favoring perennial persistence rather than maximal seasonal growth (Cruz-Cárdenas et al., 2019). Because aerial roots emerge from stem nodes, variation in nodal development and tillering may influence ARLN independently of plant height (Burton et al., 2013; Chen et al., 2020; Chen et al., 2022b). Similarly, internode elongation influences canopy positioning and leaf spacing but does not necessarily promote aerial root production (Fournier & Andrieu, 2000; Dai et al., 2025). For example, *Z. luxurians* exhibited relatively few but thicker aerial roots, illustrating that individual components of aerial root architecture need not covary. Together, these patterns suggest that aerial root differentiation may arise partly from broader developmental and architectural variation rather than selection specifically for N₂ fixation.

Considerable within-taxon variation was particularly evident in *Z. mays* ssp. *mexicana* and *Z. mays* ssp. *parviglumis*, consistent with previously documented diversity in cultivated maize root and mucilage traits (Van Deynze et al., 2018; Gao et al., 2023; Connolly et al., 2025; Maleki et al., 2026). However, each progenitor taxon was represented by nine accessions, compared with one to three accessions per non-progenitor taxon. Their greater observed within-taxon variation may therefore partly reflect more extensive sampling, limiting comparisons of phenotypic diversity across taxa.

Phenotypic divergence among and within taxa may also reflect the contrasting ecological and climatic environments occupied by wild *Zea* taxa (Rivera-Rodríguez et al., 2019). This interpretation is consistent with previous findings in geographically diverse maize genotypes, in which variation in aerial root mucilage production was associated with climatic conditions at their sites of origin, suggesting that environmental gradients may have contributed to the differentiation of these traits (Nazari et al., 2020; Berauer et al., 2023). For example, *Z. mays* ssp. *mexicana* generally occurs in cooler highland environments, whereas *Z. mays* ssp. *parviglumis* occupies warmer, lower-elevation habitats (Hufford et al., 2012). Both subspecies exhibit population differentiation associated with environmental gradients, particularly elevation (Pyhäjärvi et al., 2013). Similar patterns of local adaptation along elevational gradients have been documented in cultivated maize landraces (Mercer et al., 2008; Mercer & Perales, 2019; Janzen et al., 2022). By contrast, perennial taxa such as *Z. diploperennis* and *Z. perennis* have more restricted distributions (Sánchez González et al., 2018). Genomic evidence further supports differentiation across environmental gradients (Chen et al., 2022a; Guo et al., 2023). Thus, the observed diversity in aerial root architecture and mucilage production may reflect both developmental and ecological differentiation, although the adaptive significance of these traits remains unresolved (Laspisa et al., 2025; Nazari et al., 2026).

## Aerial root and mucilage traits are decoupled from biological N_2_ fixation

Despite pronounced variation in aerial root development and mucilage production, δ¹⁵N and %Ndfa did not differ significantly among taxa or accessions. This is surprising, given that aerial root traits may influence associative N₂ fixation by providing surfaces for microbial colonization and carbohydrate-rich mucilage that supports diazotrophic communities and nitrogenase activity (Rosenblueth et al., 2018; Van Deynze et al., 2018; Gao et al., 2023). In Mexican Sierra Mixe maize, mucilage-associated diazotrophs contribute substantially to plant N acquisition (Van Deynze et al., 2018), and aerial root diameter has been associated with mucilage production and nitrogenase activity (Pankievicz et al., 2022). Moreover, aerial root layer number predicted %Ndfa across diverse Mexican maize landraces (Connolly et al., 2025). However, the absence of corresponding differentiation in %Ndfa in our study suggests that greater aerial root development does not necessarily translate into greater proportional atmospheric N acquisition. As discussed above, this pattern may partly reflect the multifunctionality of aerial roots and the developmental and ecological processes underlying their expression (Wagner, 2021; Xiong et al., 2024; Capparotto et al., 2026).

BNF in cereals is strongly context dependent (Peoples et al., 2015; Ladha et al., 2022). Diazotrophic activity requires suitable microbial communities and depends on carbon supply, N availability, oxygen, moisture, and humidity (Bennett et al., 2020; Rosenblueth et al., 2018; Guo et al., 2023). In particular, nitrogenase activity is sensitive to oxygen availability and moisture conditions and can be suppressed by available N (Hoffman et al., 2014; Smercina et al., 2019; Bloch et al., 2020; Wen et al., 2021; Martinez-Feria et al., 2024). Although mucilage is produced by diverse maize accessions, substantial nitrogenase activity may be restricted to particular genetic backgrounds (Gao et al., 2023), while field estimates of %Ndfa vary with accession, fertilization, reference plant choice, and management conditions (Wen et al., 2021; Connolly et al., 2025). Unlike our study of wild *Zea* under low-N conditions, Connolly et al. (2025) evaluated primarily Mexican maize landraces under contrasting N fertilization regimes and detected variation in %Ndfa associated with fertilization and, depending on the reference plant, accession identity. Differences in host genetic backgrounds and experimental conditions may therefore have contributed to these contrasting findings. Furthermore, fluctuating humidity and potential variation in mucilage-associated diazotrophic communities may have influenced the expression of BNF under our field conditions. However, because microbial community composition and nitrogenase activity were not directly assessed, the relative contributions of these factors remain unresolved.

## N accumulation diverges without corresponding N fixation differences

Although %Ndfa did not differ significantly among taxa or accessions, the estimated total amount of N fixed (kg ha⁻¹) varied significantly (Fig. 5). Because the total amount of N fixed is calculated from aboveground biomass, tissue N concentration, and %Ndfa, differences in biomass production and N accumulation can influence the estimated total amount of N fixed even when %Ndfa is similar. For example, the relatively high estimated amount of N fixed in Z. mays ssp. mexicana appears to be driven primarily by its high biomass production, whereas in Z*. mays* ssp*. huehuetenangensis*, it appears to reflect a relatively high %Ndfa despite intermediate biomass production. In contrast, despite exhibiting the highest tissue N concentration and a relatively high estimated %Ndfa, *Z. perennis* fixed comparatively little N, likely owing to its low biomass production. These contrasting patterns highlight how differences in plant productivity and proportional atmospheric N acquisition can contribute differently to absolute N fixation across wild *Zea* taxa. This distinction is important because %Ndfa represents the relative contribution of atmospheric N to plant N acquisition, whereas the total amount of N fixed represents the estimated quantity of atmospheric N accumulated in aboveground biomass per unit area, an ecologically and agronomically relevant measure. Greater total amounts of N fixed therefore do not necessarily indicate greater nitrogenase activity or more effective diazotrophic associations.

Despite the absence of significant differences in %Ndfa, tissue N concentration varied significantly among taxa and accessions, highlighting the distinction between plant N status and the proportion of N derived from atmospheric fixation. Differences in plant N status may reflect variation in soil N uptake, growth, tissue allocation, and N use efficiency (Subedi & Ma, 2005; Kiba & Krapp 2016; Lynch, 2019; Vallicrosa et al., 2025). Belowground root architecture and tillering may be particularly important in this context, as they influence soil exploration, nutrient acquisition, biomass production, and N allocation. In maize and its wild relatives, root phenotypes strongly influence nutrient capture efficiency, with *Z. mays* ssp. *parviglumis* exhibiting plastic responses to low N availability, including changes in root:shoot allocation and tiller production (Gaudin et al., 2011). In our study, *Z. perennis* exhibited the highest tissue N concentration, significantly exceeding that of *Z. nicaraguensis*, which did not differ significantly from any other taxon. These differences may be associated with contrasting growth architectures, including variation in tillering, branching, and biomass allocation. For example, the capacity of perennial teosintes such as *Z. perennis* and *Z. diploperennis* to produce numerous tillers may influence whole-plant N demand and allocation. However, the contributions of belowground root architecture and tillering to the observed differences in tissue N concentration remain unresolved.

More broadly, selection on root architecture in wild grasses may favor soil N acquisition independently of N₂ fixation. Grasses can respond to N limitation through multiple soil-foraging strategies, including changes in rooting depth, lateral-root proliferation, nodal root number and diameter, and the capacity for nitrate and ammonium uptake (Fitter & Stickland, 1991; Lynch, 2019). In maize, root system architecture influences N uptake efficiency, and deeper or otherwise more efficient root systems can improve capture of mobile nitrate from the soil profile (Lynch, 2019). For example, reduced numbers of belowground nodal roots can promote deeper rooting and improve N acquisition under N limitation (Saengwilai et al., 2014; Lynch, 2019). If differentiation in aerial root architecture reflects broader differences in root system development, some of the observed variation among wild ***Zea*** taxa may be associated with alternative strategies for acquiring spatially and temporally heterogeneous soil N rather than specialization for BNF. Such alternative N acquisition strategies could contribute to differentiation in plant N status without corresponding differences in %Ndfa (Yao et al., 2026).

Methodological factors may also influence the interpretation of these findings. The δ¹⁵N natural abundance approach integrates N acquisition over time, potentially limiting the detection of small or transient contributions from BNF (Unkovich et al., 2008; Kalcsits et al., 2014). In addition, %Ndfa estimates can vary with reference plant choice (Montañez et al., 2009; Connolly et al., 2025; Maleki et al., 2026). Therefore, although we detected no significant differences in %Ndfa, we cannot exclude biologically meaningful variation in atmospheric N acquisition that was not resolved by our isotopic measurements.

## Implications for domestication and evolution

Domestication has been hypothesized to alter plant traits related to microbial interactions, potentially reducing reliance on biological N₂ fixation under high-input systems (Hake & Ross-Ibarra, 2015; Zhang et al., 2023; Maleki et al., 2026). However, the occurrence of aerial roots and mucilage production across wild *Zea* taxa suggests that the phenotypic foundations of these associations likely preceded maize domestication. From a trait-based ecological perspective, domestication often acts on pre-existing functional syndromes rather than creating entirely novel phenotypes, with crop progenitors exhibiting trait combinations that may have facilitated cultivation (Milla et al., 2015; Milla, 2023; Alam & Purugganan, 2024; Romero et al., 2025). Thus, the greater aerial root development observed in crop progenitor taxa may reflect inherited developmental strategies rather than adaptations specifically associated with N₂ fixation. Their potential contribution to BNF may instead represent one of several functions arising from these pre-existing traits (Sasse et al., 2018; Favela et al., 2026). The considerable phenotypic diversity observed among wild *Zea* taxa provides a basis for investigating the evolutionary origins and sources of variation in BNF-associated traits in cultivated maize. However, the absence of corresponding differentiation in %Ndfa suggests that exploiting this diversity for crop improvement will require evaluating host phenotypes alongside microbial functional characteristics and environmental conditions. Integrating these components may help identify genetic resources and trait combinations that enhance BNF in cultivated maize.

## Conclusion

This study demonstrates that wild *Zea* taxa harbor substantial diversity in aerial root traits, mucilage production, and tissue N concentration. By explicitly separating taxon-level and accession-level variation, we show that traits putatively associated with N₂ fixation vary considerably both among and within wild *Zea* taxa, with crop progenitors generally exhibiting greater aerial root development than non-progenitor taxa. However, this pronounced phenotypic differentiation was not accompanied by significant differences in δ¹⁵N or %Ndfa among taxa or accessions. These findings suggest that phenotypic differentiation alone may be insufficient to predict atmospheric N acquisition, although the functional contributions of individual aerial root and mucilage traits to BNF remain unresolved. The estimated total amount of N fixed (kg ha⁻¹) differed significantly among taxa and accessions, highlighting how variation in biomass production and tissue N concentration can influence the total amount of N fixed even in the absence of significant differences in %Ndfa. From an evolutionary perspective, the diversity of BNF-associated traits among wild *Zea* taxa provides a foundation for investigating their evolutionary origins and the sources of variation in cultivated maize. Future work should integrate host phenotypes, microbial functional characteristics, and environmental conditions with direct assessments of N₂ fixation to establish the functional significance of this diversity. Such an approach will be essential for determining whether and how wild genetic resources can be exploited to enhance BNF and improve N sustainability in maize production systems.

## Acknowledgements

We thank the staff of the Waterman Agricultural and Natural Resources Laboratory and members of the Mercer Lab, particularly Meena Jayaraman, Brittany Lewis, and Yudai Takenaka, for their assistance with fieldwork during the 2023 and 2024 growing seasons. We also thank the USDA North Central Regional Plant Introduction Station (NCRPIS), the International Maize and Wheat Improvement Center (CIMMYT), and Walter Goldstein at the Mandaamin Institute for providing germplasm. This research was partially supported by the USDA National Institute of Food and Agriculture (grant no. 20226701337080 and Hatch project OHO01499) and the Ohio Agricultural Research and Development Center at the Ohio State University (manuscript number HCS-XXX). The funders had no role in the study design; data collection, analysis, or interpretation; manuscript preparation; or the decision to submit the manuscript for publication.

## Author contributions

KeM performed the experiments and collected the data, analysed the data, and drafted the manuscript. LC, and NL performed the experiments, and collected the data and revised the manuscript. KM, VB, HP, and RD developed the core idea of the project. KM and RD provided funding and supervision of all aspects of the project. KM, RD, AL, VB, and HP revised the manuscript for important intellectual content.

## Data availability

Data will be made available on request.

