## Supplementary file for "Unraveling the diversity of N-fixing traits and fixation rates in wild *Zea* taxa"

**Trait measurement**

The traits used in this study were measured using standardized methods tailored to each trait. To obtain trait data, three plants per subplot marked for harvest were cut at the R1–R2 growth stages (silking to blister). At this time, plants had fully developed aerial roots, and mucilage secretion passed its peak, allowing consistent measurements across accessions.

***Plant height****:* This trait was measured from the base of the plant to the collar of the newest fully formed leaf. Data collection for plant height was conducted at the time of harvest (the R1–R2 growth stages).

***Number of nodes with aerial roots:*** The quantification of visible nodal roots and nodes on each plant was conducted manually. This study employed the numbering system of aerial root layer number (ARLN) as described by Zhang et al. (2018). In this system, the base layer of brace roots at the soil surface was designated as '0'. Subsequent layers above the soil surface, including the second brace root layer (‘1’) and any aerial nodes, were numbered starting from '2' and upwards. This methodical approach ensures a standardized and replicable measurement of nodal roots and nodes across all plants (the R1–R2 growth stages).

***Diameter of aerial roots:*** The thickness of nodal roots was measured using calipers. Root diameter measurements were taken on three different roots, utilizing a degree-based system to standardize the process. In this system, we conceptualize the arrangement of roots around the stem as if they were positioned along the degrees of a circle. Measurements were conducted at specific positions of 0°, 120°, and 240°. Calipers were placed approximately 2 cm below the point where each root emerged from the main stem. By selecting roots at different angular positions around the stem, we ensured a representative sampling of root orientations. Whenever possible, the youngest aerial roots emerging from higher nodes were measured.

***Length of the first and second internodes:*** The lengths of the internodes were measured. Specifically, the first internode length was determined by measuring the distance between the first two nodes with aerial roots, while the second internode length was assessed by measuring the distance between the second and third nodes with aerial roots. This measurement was taken from the base of one node to the top of the subsequent node, ensuring accuracy and consistency in the data collected.

***Mucilage rating****:* This trait was evaluated through a qualitative assessment using a predefined scale designed to capture both the amount and consistency of mucilage produced by each plant. Mucilage production was rated on a scale from 0 to 3, where a rating of 0 indicates absence of mucilage and 3 signifies abundant mucilage visibly dripping from aerial roots (Fig. S2). Observations were conducted once per week throughout the growing season and additionally following rainfall events, as increased relative humidity promotes mucilage secretion. Assessments were focused on younger aerial roots, which are more likely to exude mucilage than older nodes. The resulting mucilage ratings were subsequently used as input for logistic regression analyses to model the probability of mucilage occurrence across accessions and environments.

**Nitrogen fixation measurement**

***^15^N Natural Abundance***

The ratios of nitrogen isotopes in different maize accessions were analyzed using whole plant material. The ^15^N natural abundance method relies on the relative abundance of the stable isotope ^15^N in the atmosphere and soil, with ^15^N abundance being more abundant in the soil than in the air. As a consequence, plants that derive N from the atmosphere will exhibit reduced δ^15^N levels when compared to reference non-N-fixing plants. Plants were harvested at the VT and R1 (before flowering to silking) stages and processed through a woodchipper specifically designated for this purpose. The wet weight of the plant biomass was recorded before drying the samples completely at 55°C, after which the dry weight was noted. After chipping, three whole plants (where available), a subsample of the homogenized tissue was taken and placed in a dryer until the samples reach a consistent level of dryness. These dry subsamples were ground using a Udy Mill grinder, optimized for the rapid, uniform grinding of a wide variety of plant samples, including conventional corn and sunflower, which are included for comparative purposes. The grinder was meticulously cleaned between uses with a vacuum, air compressor, and 80% ethanol to minimize cross-contamination between samples from different subplots. Each sample was ground to a fine, 100-mesh powder, and approximately 10-20g of each sample was processed to this degree of fineness.

For the δ^15^N analysis, we employed the natural abundance method to measure the extent of atmospheric N_2_ fixation in the plants. This method was based on the ratio of naturally occurring δ^15^N and δ^14^N isotopes. By comparing the δ^15^N ratio of a focal accession with reference plants, we can calculate the percentage of nitrogen derived from the atmosphere (%Ndfa = [(δ^15^N reference - δ^15^N focal)/ (δ^15^N reference – B)] x 100), where B represents the δ^15^N abundance in air, assumed to be zero. For the isotopic analysis, approximately 5 mg of plant tissue was weighed into tin capsules and combusted in an elemental analyzer (CHN EA 1108, Carlo Erba Instruments, Italy) at temperatures up to 1800°C. The resulting nitrogen oxides (NOx) were converted to nitrogen (N_2_) and then separated using a chromatographic column. A portion of the N_2_ gas was directed to a thermal conductivity detector for % N_2_ quantification, while another portion was analyzed for δ^15^N isotopic composition using a Delta V Advantage Isotope Ratio Mass Spectrometer (IRMS). The δ^15^N abundances were expressed as δ^15^N [‰], calculated as [(R_sample - R_standard) - 1] * 1000, where R represents the δ^15^N / δ ^14^N ratio (atom %) of the sample and the standard. The standard for this measurement is atmospheric δ^15^N_2_ , with an δ^15^N abundance of 0.00366295. This detailed and systematic approach to δ^15^N isotope measurements enabled us to accurately assess the nitrogen fixation component of the different *Zea* taxa.

**Table S1.** List of accessions used in this study.

| Accession | Name | Taxon | Elevation (m) | Origin |
| --- | --- | --- | --- | --- |
| PI 615697 | Chinandega | *Zea nicaraguensis* | 9 | Nicaragua |
| PI 701893 | Mexico | *Zea mays L. subsp. parviglumis* | 1311 | Mexico |
| PI 701862 | Mexico | *Zea mays L. subsp. mexicana* | 540 | Mexico |
| PI 566673 | Durango | *Zea mays L. subsp. mexicana* | 1950 | Mexico |
| PI 566682 | Ciudad de México | *Zea mays L. subsp. mexicana* | 2250 | Mexico |
| PI 441934 | Huehuetenango | *Zea mays L. subsp. huehuetenangensis* | 1350 | Guatemala |
| Ames 21875 | Mexico | *Zea perennis* | _ | Mexico |
| Ames 21808 | Guerrero | *Zea mays L. subsp. parviglumis* | _ | Mexico |
| Ames 21890 | Jalisco | *Zea diploperennis* | 1950 | Mexico |
| PI 658210 | Mexico | *Zea mays L. subsp. parviglumis* | 1207 | Mexico |
| PI 701875 | Mexico | *Zea mays L. subsp. mexicana* | 1766 | Mexico |
| Ames 21882 | Jalisco | *Zea perennis* | 2150 | Mexico |
| Ames 28133 | Nayarit | *Zea mays L. subsp. parviglumis* | 856 | Mexico |
| PI 566688 | Guerrero | *Zea mays L. subsp. parviglumis* | 1700 | Mexico |
| PI 701854 | Mexico | *Zea mays L. subsp. mexicana* | 2086 | Mexico |
| Ames 28134 | Nayarit | *Zea mays L. subsp. parviglumis* | 1300 | Mexico |
| PI 462368 | Jalisco | *Zea diploperennis* | 1925 | Mexico |
| PI 701856 | Michoacán de Ocampo | *Zea mays L. subsp. mexicana* | 1990 | Mexico |
| PI 658212 | Guerrero | *Zea mays L. subsp. parviglumis* | 1340 | Mexico |
| Ames 21801 | Guerrero | *Zea mays L. subsp. parviglumis* | _ | Mexico |
| PI 701866 | Mexico | *Zea mays L. subsp. mexicana* | 1853 | Mexico |
| Ames 21857 | _ | *Zea mays L. subsp. mexicana* |  | _ |
| PI 343233 | Huehuetenango | *Zea mays L. subsp. huehuetenangensis* | 1510 | Guatemala |
| Ames 21785 | Guerrero | *Zea mays L. subsp. parviglumis* | 1300 | Mexico |
| PI 441933 | Jutiapa | *Zea luxurians* | 1050 | Guatemala |
| PI 701870 | Mexico | *Zea mays L. subsp. parviglumis* | 646 | Mexico |
| PI 658199 | Mexico | *Zea mays L. subsp. mexicana* | 2575 | Mexico |
| Ames 21879 | Jutiapa | *Zea luxurians* | 800 | Mexico |
| Sorghum Sudangrass | _ | _ | _ | _ |
| Painted Mountain | _ | _ | _ | _ |
| Sunflower | _ | _ | _ | _ |
| FOS 8500 | _ | _ | _ | _ |

**Figure S1.** Least squares means (± SE) of first and second internode measured across *Zea* taxa, estimated from generalized linear mixed models. Different lowercase letters indicate significant differences among taxa based on Tukey–Kramer multiple comparisons (α = 0.05). Bar colors distinguish progenitor taxa (red) from non-progenitor taxa (teal).

**Figure S2.** Least squares means (± SE) of first and second internode measured cross different accessions of various *Zea* taxa, estimated from generalized linear mixed models. Different lowercase letters indicate significant differences among taxa based on Tukey–Kramer multiple comparisons (α = 0.05). Bar colors distinguish different taxa.

**Figure S3.** Least squares means (± SE) of BNF, δ¹⁵N and total nitrogen content measured based on different reference plants (sunflower, sorghum Sudangrass, painted mountain and FOS 8500) across *Zea* taxa, estimated from generalized linear mixed models. Different lowercase letters indicate significant differences among taxa based on Tukey–Kramer multiple comparisons (α = 0.05). Bar colors distinguish progenitor taxa (red) from non-progenitor taxa (teal). Positive values indicate the amount of nitrogen fixed in percentage while negative values represent lack of fixation (indicated by the letters NF for ‘no fixation’).

**Figure S4.** Least squares means (± SE) of BNF (Ndfa%) across different accessions of various *Zea* taxa, estimated from generalized linear mixed models. Different lowercase letters indicate significant differences among taxa based on Tukey–Kramer multiple comparisons (α = 0.05). NF refers to no fixation being observed.
